# Neurofeedback training for auditory entrainment echoes

**DOI:** 10.64898/2026.12.16.772808

**Authors:** Florian H. Kasten, Burkhard Maess, Benedikt Zoefel

## Abstract

Entrainment echoes are brain responses that emerge after rhythmic stimulation has ended and occur at the preceding stimulus rate. Previous work has shown that entrainment echoes produced by rhythmic speech originate from the cerebellum and are associated with temporal predictions. However, their replicability, occurrence across different stimulus rates or languages, and modifiability remain poorly understood. Here, we investigated entrainment echoes elicited by rhythmic speech and tested whether they could be modulated using neurofeedback. Participants listened to German speech sequences presented at 3 or 7.5 Hz while brain activity was recorded with magnetoencephalography (MEG). We replicated entrainment echoes in the source-localised cerebellar regions Crus I/II, with a topographical distribution of sensor-level responses that closely resembled previous findings. Rate-specific responses in Crus I/II were relatively weak during stimulus presentation but became dominant after stimulus offset, supporting a distinction between entrainment and entrainment echoes. We used neurofeedback to train participants to increase the similarity between responses at a left temporal MEG sensor and a phase template, thereby increasing phase consistency across trials. A control condition used a phase template mismatched to the stimulus rate. We tested whether this training enhanced cortical entrainment echoes and reduced the typically dominant cerebellar echoes. Neurofeedback did not increase phase similarity or entrainment echoes at the targeted sensor or in left temporal regions, nor did it affect cerebellar entrainment echoes. However, it produced a progressive decrease in phase similarity and rate-specific responses in right fronto-temporal regions and altered cortico-cerebellar connectivity during the echo period. Together, these findings establish cerebellar entrainment echoes as a replicable phenomenon and provide preliminary evidence that their associated network dynamics can be modulated through neurofeedback.

## Introduction

Entrainment echoes are rhythmic neural responses that follow the offset of rhythmic (sensory or electrical) stimulation and are particularly strong after intelligible speech^1–3^. They are characterised by rate-specific activity, i.e. neural responses at a frequency corresponding to the preceding stimulus rate. Originally, entrainment echoes played a crucial role in distinguishing entrained neural oscillations from other brain responses that are not endogenously rhythmic^2,4,5^. However, in recent years, their interpretation has expanded, and entrainment echoes became an important indicator of the cerebellum’s role in temporal predictions and speech processing.

Source-level analyses of magnetoencephalography (MEG) data^1^ revealed that entrainment echoes, measured during short silent periods between sequences of rhythmically presented words, originate from Crus I/II. These cerebellar subregions are relatively recently evolved^6^, form part of the human “language network”^7^ and are associated with speech perception rather than production^8^. Further analyses demonstrated directed rate-specific connectivity from Crus I/II to the left inferior frontal gyrus (IFG), a region strongly associated with predictions in speech processing^9–11^. Cerebellar activity and associated cortico-cerebellar connectivity at the stimulus rate were relatively weak or absent during rhythmic speech sequences, but became dominant after their offset^1^. Entrainment echoes are therefore not a mere continuation of previous activity, but are triggered by stimulus offsets. Moreover, the fact that entrainment echoes represent the stimulus rate after the stimulus has ended and when an update of temporal predictions (induced by the stimulus rhythm) is required, identifies these echoes as a potential neural correlate of temporal predictions.

The aim of the current study was twofold. First, we tested whether cerebellar entrainment echoes can be replicated using a different language (German rather than English^2^) and at other speech rates (3 Hz and 7.5 Hz rather than 2 Hz and 3 Hz^2^). Second, we tested whether entrainment echoes can be induced in auditory cortical areas through neurofeedback, and how this manipulation affects entrainment echoes in the cerebellum.

Neurofeedback works by extracting the measure of interest (here: entrainment echoes) from the neurophysiological (here: MEG) signal and providing participants with an arbitrary means of feedback that reflects the current status of this measure. For example, previous work has adapted visual or acoustic stimulus features (e.g., the colour of a square or the pitch of a pure tone) according to the amplitude of neural oscillations^12–14^. Participants were only told to change the relevant stimulus feature, but were unaware of its link to their oscillations. In this way, they implicitly learnt to regulate their oscillations which led to improvements in a cognitive task^12^. Nowadays, neurofeedback is increasingly used in clinical practice^13^.

In the current study, we used real-time MEG signal analyses to extract neural responses during and after rhythmic speech sounds (**Fig. 1A**). They were extracted from an MEG sensor associated with auditory cortical activity and that typically shows strong entrainment (i.e. a phase-locked response to the stimulus) but weak entrainment echoes (**green** sensor in **Figs. 1B, 2A**). Participants received continuous feedback on how similar the phase of their response at this sensor was to an individual response template established from the same sensor during a baseline recording (**Fig. 1C**). We hypothesized that participants could use the feedback to produce stronger entrainment during rhythmic speech sounds, and possibly stronger entrainment echoes in a subsequent silent period, in auditory cortical regions. Given that typical entrainment echoes are dominated by the cerebellum^1^, we expected that stronger cortical echoes through neurofeedback would be accompanied by weaker entrainment echoes in the cerebellum, and weaker or altered associated cortico-cerebellar connectivity. Such an effect would also suggest that entrainment echoes are more than a passive response to the offset of a rhythmic stimulus: Rather, they can be regulated actively and are sensitive to related changes in other brain regions.

**Figure 1.**
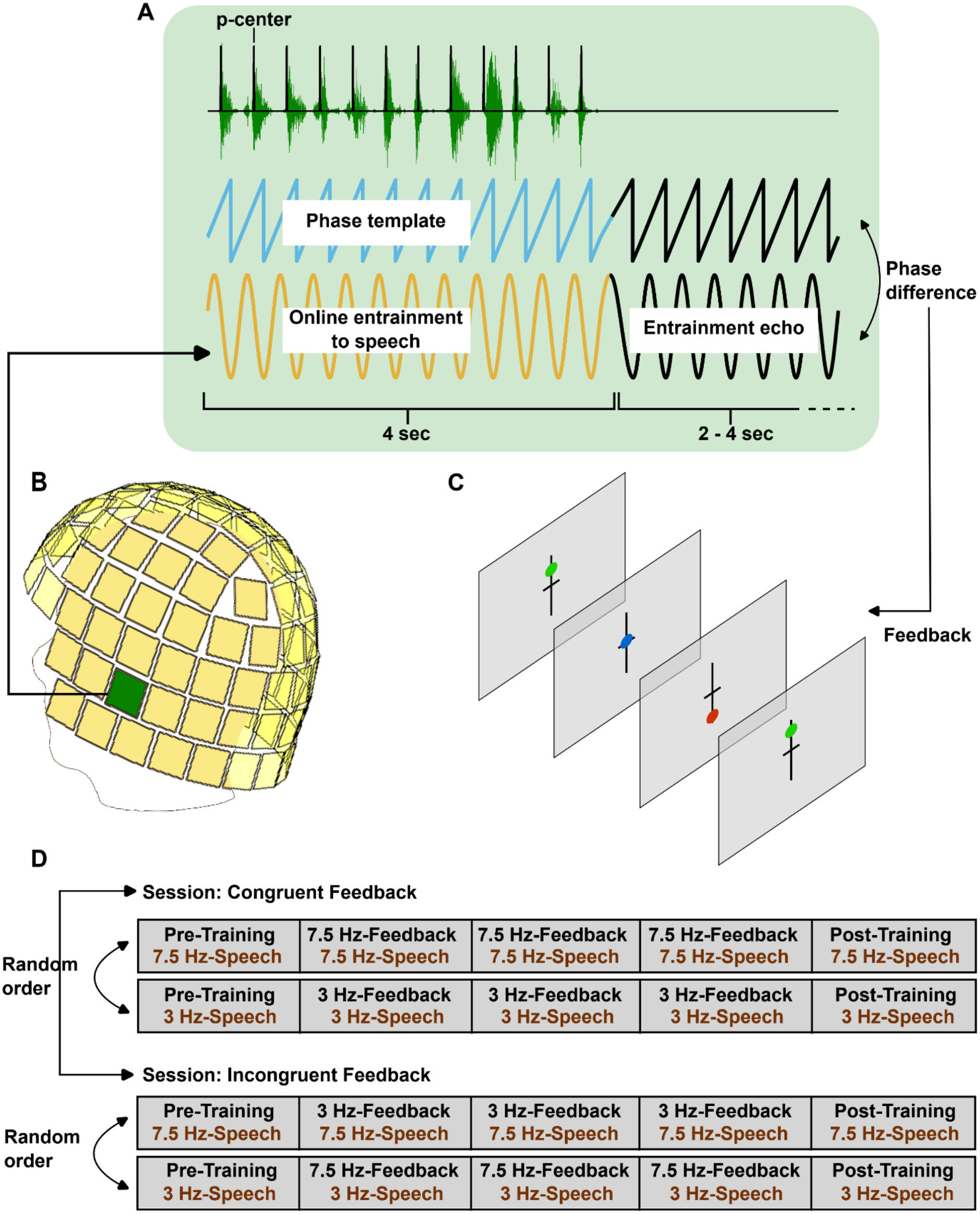
Experimental Paradigm. **A.** Each trial consisted of a 4-s sequence of monosyllabic words (green), during which entrainment was measured, followed by a 2-4 s silent period, during which entrainment echoes were measured. The words were recorded to a metronome beat, such that their perceptual centers (black lines) were equally spaced and sequences perceived rhythmically. The metronome beat itself was not presented to participants. During a pre-training baseline (cf. panel D), an individual phase template was constructed based on participants’ typical responses to the stimulus, measured at an MEG sensor associated with auditory cortical activity. Entrainment and entrainment echo were modelled as two distinct phenomena that are not necessarily correlated in phase (see Online Data Processing). **B.** Location of the MEG sensor used to construct the phase template and provide neurofeedback. **C.** During subsequent neurofeedback training, responses recorded at this sensor were converted to feedback values. Throughout each trial, including both the speech sequence and the subsequent silent period, participants were instructed to move a circle toward its topmost vertical position. Unbeknownst to participants, the circle’s position reflected the phase similarity between their ongoing neural response at the feedback sensor and their individual phase template, with topmost position corresponding to the highest similarity. **D.** Participants completed two sessions on separate days, one with congruent and one with incongruent feedback. Each session comprised a pre-training baseline, three neurofeedback training blocks, and a post-training baseline without feedback. During neurofeedback, the neural frequency used to calculate phase similarity either matched (congruent condition) or did not match (incongruent condition) the rate of the speech sequence.

**Figure 2.**
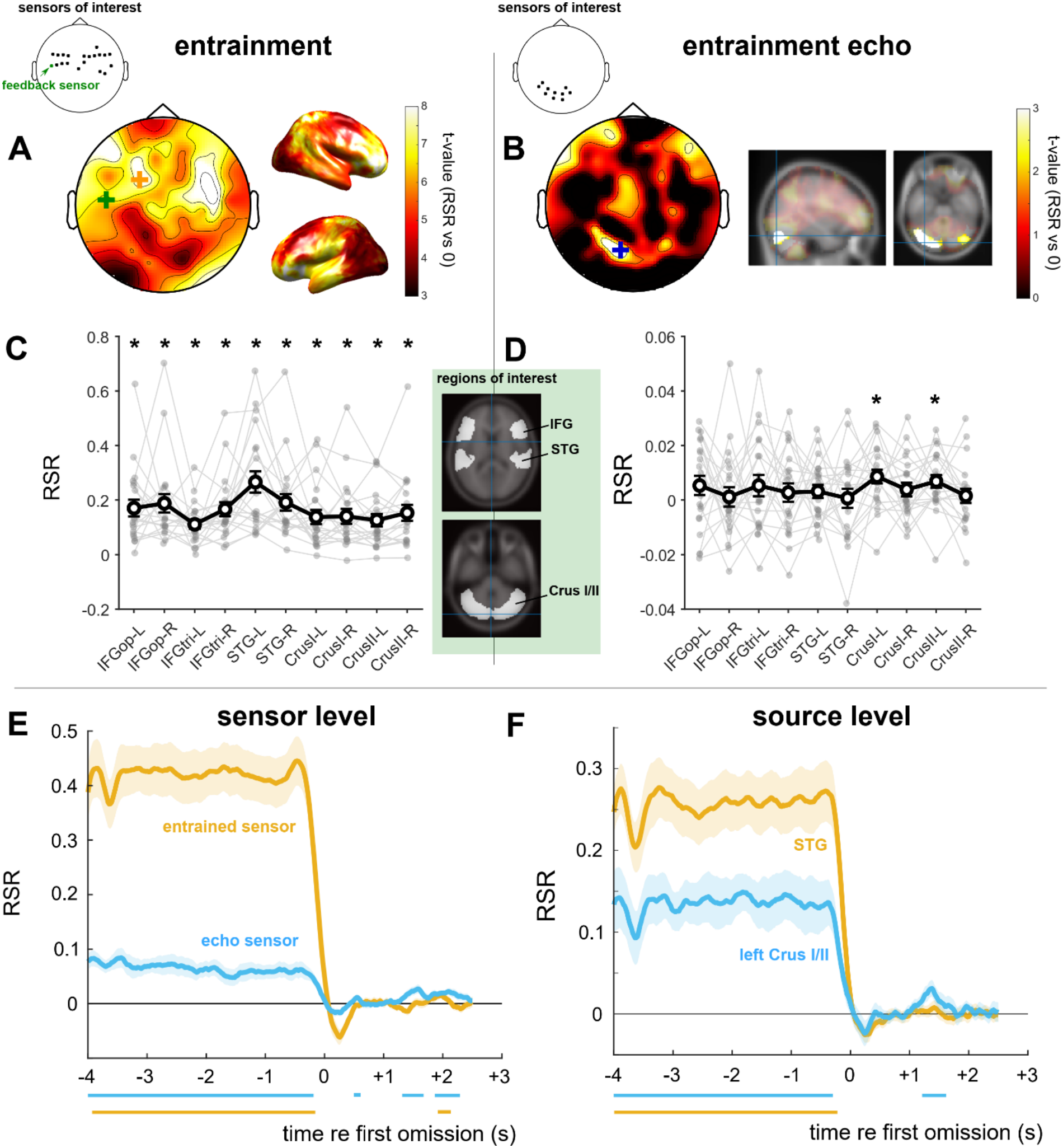
Rate-specific response (RSR) results. **A,B.** RSR (as t-values from a contrast against 0) at all MEG sensors (topographies) and their source localisation during speech sounds (entrainment, A) and the subsequent silent period (entrainment echo, B). The insets show the location of sensors of interest for statistical analyses. The green markers in A illustrate the position of the sensor used for neurofeedback. The orange (A) and blue (B) plus signs illustrate the sensor selected for time-resolved RSR in panel E. **C,D.** RSR in selected ROIs. ROIs are illustrated in the box shaded green. The faint lines and filled circles show data from individual participants. The thicker lines and open circles with error bars correspond to the group average and its standard error of the mean (SEM), respectively. Asterisks indicate RSR > 0 (t-test, p < 0.05, FDR-corrected). IFGop: Inferior Frontal Gyrus, pars opercularis; IFGtri: IFG, pars triangularis; STG: Superior Temporal Gyrus (including Heschl’s Gyrus); L: left hemisphere; R: right hemisphere. **E,F.** RSR as a function of time, for two selected sensors (E) and ROIs (F), respectively. The shaded areas depict the SEM. Horizontal lines illustrate time points where the RSR is significantly larger than 0 (FDR-corrected p < 0.05).

## Results

### Overview of the experimental paradigm

Participants listened to regular sequences of monosyllabic German words that were presented at 3 Hz or 7.5 Hz (one rate per experimental block) and separated by silent intervals of 2-4 s (**Fig. 1A**). They received continuous feedback based on the phase difference between their instantaneous response and their typical (template) phase at that time point within the trial as determined during a pre-training baseline recording. Feedback was conveyed by a circle (**Fig. 1C**) whose vertical position and colour indicated this phase similarity between the current response and the template (topmost position and blue colour for highest similarity, lowest position and red colour for lowest similarity).

On a separate day, participants completed a control condition (within-subject design; **Fig. 1D**). In this condition, participants received feedback based on a frequency in the MEG signal that was unrelated to the stimulus rate. That is, the feedback was based on the alignment between their 3-Hz phase and the 3-Hz template during 7.5 Hz speech, and vice versa. We refer to this condition as “incongruent”, as the stimulus rate and the neural frequency used for feedback mismatched. This control was designed to isolate effects of stimulus-specific neurofeedback from the effect of feedback per se: Participants were only trained to enhance responses related to the stimulus rate (i.e. their putative entrainment and entrainment echo) in the congruent condition, but were exposed to feedback in both conditions. On each of the two days (congruent or incongruent feedback in random order), participants completed one pre-training baseline recording, followed by three neurofeedback blocks and a post-training baseline recording. When asked whether they had the impression of being able to regulate their brain activity during neurofeedback, 17 out of 21 participants answered “yes” in the congruent condition, and 14 out of 21 answered “yes” in the incongruent condition.

We first report results for entrainment echoes and associated cortico-cerebellar connectivity without considering neurofeedback effects, i.e. averaged across block type (baseline or neurofeedback) and feedback conditions (congruent or incongruent). We then describe how neurofeedback influenced these results, by contrasting echoes and connectivity during and after training between feedback conditions, and by testing how they changed throughout the course of the experiment.

### Cerebellar entrainment echoes are replicable

As in previous work, we quantified entrainment and its echo through the rate-specific response (RSR) index^2^ (see MEG Data Processing). The RSR is based on inter-trial coherence (ITC), a measure that is high if the phase of a response, at a given frequency and time, is coherent across trials. The RSR contrasts the ITC at a frequency that corresponds to the stimulus rate (e.g., 3-Hz ITC during or after 3-Hz speech) with the ITC at the same frequency but during or after a different stimulus rate (e.g., 3-Hz ITC during or after 7.5-Hz speech). In this way, the RSR isolates responses that are specific to the stimulus rates from other, more generic responses (e.g., a response evoked by a stimulus omission that contains power at low frequencies across most stimulus rates). We defined the presence of entrainment and entrainment echoes as an RSR larger than 0 during and after speech sequences, respectively (see Statistical Analyses).

**Fig. 2A-D** shows the RSR (as t-values from a contrast against 0) from two selected time windows: One during the regular speech sequences (quantifying entrainment) and the other during the subsequent silent period (quantifying entrainment echoes). While we show results for all MEG sensors in **Fig. 2A,B**, we focused our statistical analysis on sensors at which we had previously identified entrainment and entrainment echoes, respectively^2^. These sensors of interest are shown in the insets of **Fig. 2A,B**. Sensor-level results are complemented by whole-brain source localisation and source-level analyses of regions of interest (ROI) (illustrated in the inset of **Fig. 2C,D**).

**Fig. 2C,D** shows the source-localised RSR from several ROIs, identified in our previous work^1^ or based on their established role in speech processing^9–11^. While entrained responses were present across ROIs (all FDR-corrected p’s < .0001), entrainment was strongest in the left Superior Temporal Gyrus (STG). In contrast, entrainment echoes were only identified in the left Crus I (t(20) = 3.44, p = .001, FDR-corrected p = .013) and Crus II (t(20) = 2.97, p = .004, FDR-corrected p = .019), and to a lesser, non-significant extent in the left IFG (*pars opercularis*: t(20) = 1.51, p = .073, FDR-corrected p = .176; *pars triangularis*: t(20) = 1.36, p = .094, FDR-corrected p = .176).

**Fig. 2E,F** complements these results by showing how the RSR develops over time within trials. **Fig. 2E** illustrates results for one MEG sensor selected for its strong entrainment (**orange** plus sign in **Fig. 2A**) and one selected for its entrainment echo in both previous^2^ and the current work (**blue** plus sign in **Fig. 2B**). **Fig. 2F** illustrates results for the STG (**orange**) and the left Crus I/II (**blue**), respectively. While these analyses are not designed to test for statistical significance of the RSR (which was already tested above), horizontal lines above the panels nevertheless indicate time points where the RSR is significantly larger than 0 (FDR-corrected p < .05). Our time-resolved RSR results demonstrate that the entrainment echo shown in **Fig. 2B,D** (1) is not driven by an outlier time point, (2) occurs relatively late after stimulus offset, and (3) is present in sensors and ROIs that show relatively weak entrainment. These findings further argue against the echo being a simple continuation of the entrained response.

**Fig. S1A-D** illustrates the two ITC differences separately (ITC at 3 Hz or 7.5 Hz during a matched vs mismatched stimulus rate, respectively) that were added to calculate the RSR shown in **Fig. 2**. While the present study was not designed to compare effects at the two frequencies and we therefore refrained to contrast them statistically, separating them analytically nevertheless allowed us to judge whether one of the two drove the effects observed. We found that entrainment peaked in the left STG for both rates but was stronger at 7.5 Hz (**Fig. S1A,B**). Cerebellar entrainment echoes were present at 7.5 Hz but not at 3 Hz (**Fig. S1C,D**).

Together, we replicated entrainment echoes in the cerebellum, using a different language and other stimulus rates. These echoes occurred at strikingly similar MEG sensors and source locations (**Fig. 2B,D**) as in our previous work^1,2^, highlighting them as a robust neural phenomenon.

### No clear evidence for rate-specific connectivity, independent of feedback condition

We next examined rate-specific connectivity (RSC) between ROIs during entrainment and entrainment echoes. The RSC is equivalent to the RSR in that it isolates connectivity at the stimulus rate from more generic responses^1^ (see MEG Data Processing). However, the sign of the RSC is also meaningful as it indicates the underlying direction of connectivity (region A driving region B or vice versa).

As shown in **Fig. S2A**, no RSC was observed during entrainment (all uncorrected p > .05), replicating our previous findings^1^. During the entrainment echo (**Fig. S2B**), we found directed rate-specific connectivity from the right Crus I/II to the right IFG, but this effect did not survive correction for multiple comparisons (t(20) = 2.51, p = .02, FDR-corrected p = .25). The absence of strong RSC when pooling across conditions does not necessarily indicate an absence of rate-specific connectivity, as congruent and incongruent feedback might induce opposite connectivity patterns. We will examine differences in RSC across conditions in the more detailed analyses below.

### Neurofeedback reduces the phase similarity between right fronto-central MEG sensors and the pre-training template during the entrainment echo

We then tested whether participants were able to regulate the feedback measure provided. This measure was designed to range between 0 and 1 and to be highest when the phase difference between the current response and the pre-training template was smallest, both extracted from a left temporal MEG sensor (**green** in **Figs. 1B, 2A**) (see Online Data Processing). In the following, we use the term “*phase similarity*” for this feedback measure. Typical neurofeedback effects develop over time and we therefore expected phase similarity to increase over time, with a stronger increase in the congruent than in the incongruent condition. We did not necessarily expect a main effect of feedback condition (independent of time), but tested for this possibility in our data. **Fig. S3** confirms that the average phase similarity in neurofeedback blocks did not differ between conditions (no significant sensor-level clusters were detected). Note that in all topographies shown, phase similarity refers to the difference in phase at each of 102 MEG sensors positions and the template established *from the feedback sensor* during the pre-training baseline.

We tested for the hypothesized increase in phase similarity over time by fitting a regression line to phase similarity across the three neurofeedback blocks and comparing the line’s slope against 0 and between conditions (t-tests). Results are shown in **Fig. 3**.

**Figure 3.**
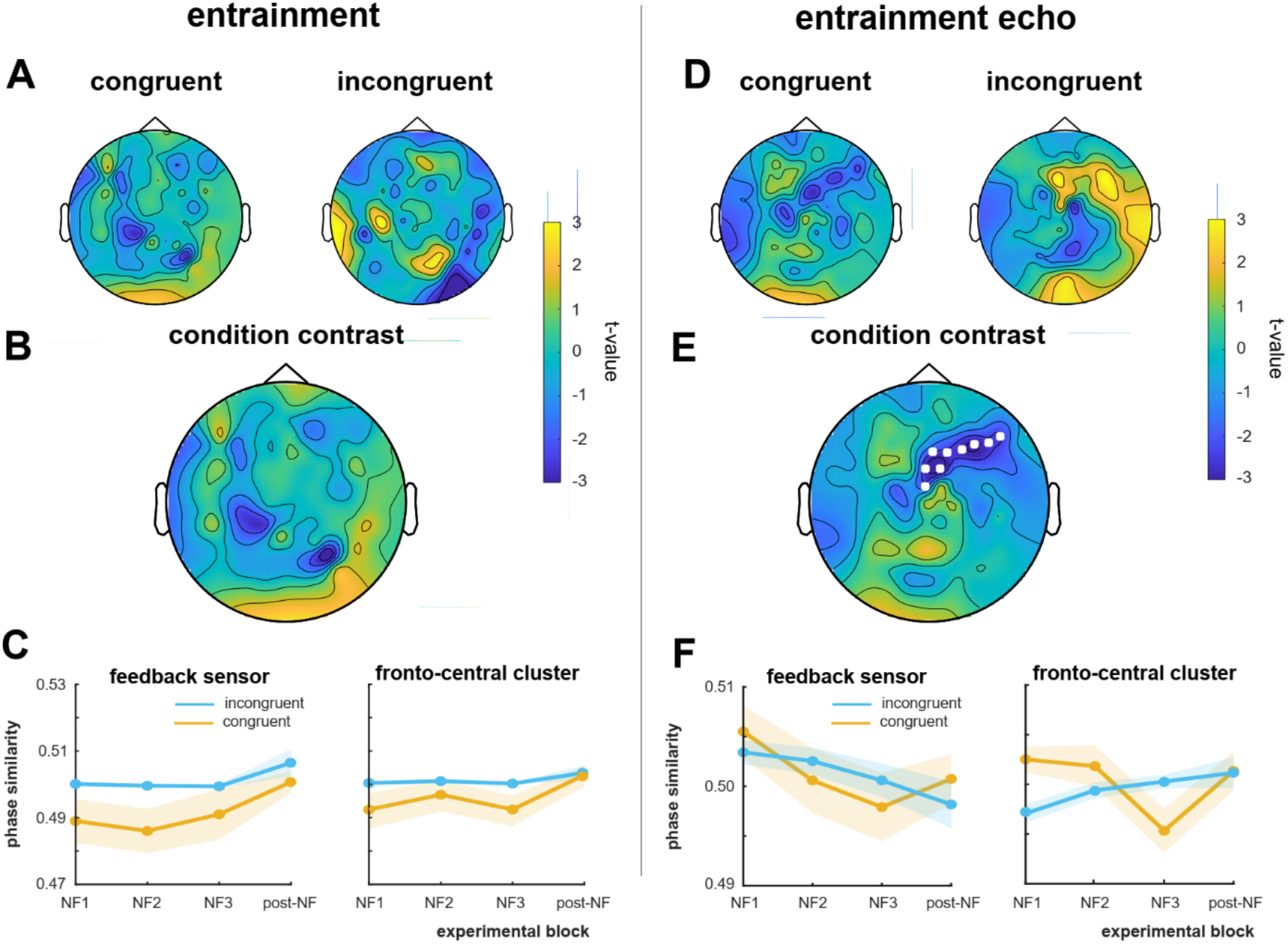
Change in phase similarity during and after neurofeedback. **A-B,D-E.** Slope of a linear regression line (A,D) fitted to phase similarity across the three feedback blocks, and its contrast between feedback conditions (B,E), expressed as t-values. In E, sensors that form a significant cluster (p < 0.05) are marked as white square symbols. **C,F.** Phase similarity values as a function of experimental block, for the feedback sensor (left) and the average across sensors from the cluster shown in E. The shaded areas depict the SEM.

During entrainment, phase similarity did not change significantly across blocks in either of the conditions, neither at the MEG sensor used for feedback (**Fig. 3C, left**; congruent: t(20) = 0.47, p = .64; incongruent: t(20) = −0.88, p = .39), nor across other MEG sensors (**Fig. 3A**; no significant clusters detected). The linear change (slope) in phase similarity did not differ significantly between congruent and incongruent conditions (**Fig. 3B**; no significant clusters detected).

During the entrainment echo, phase similarity in the MEG sensor used for feedback did not change significantly across blocks either (**Fig. 3F, left**; congruent: t(20) = −1.59, p = .13; incongruent: t(20) = −1.31, p = .20). However, we identified a cluster of right-lateralised fronto-central MEG sensors (white squares in **Fig. 3E**) where phase similarity decreased significantly more strongly during congruent than incongruent feedback (summed t = −25.76, p = .01, 9 sensors in cluster). This condition difference was only present at 7.5 Hz (**Fig. S1H**) but not at 3 Hz (**Fig. S1G**). It was driven by a decrease in phase similarity during congruent neurofeedback whereas it increased in the same sensors during incongruent neurofeedback (**Fig. 3D**; **Fig. 3F, right**).

To conclude, while neurofeedback did not increase phase similarity at the left-lateralised sensor for which feedback was provided, it *decreased* phase similarity during the entrainment echo, at right-lateralised sensors that typically show strong entrainment (compare **Figs. 3D** and **2A**). While we provide speculative explanations for this effect in the Discussion, we will first examine whether this change in phase similarity goes along with corresponding neurofeedback effects on entrainment, entrainment echo and associated connectivity.

### Neurofeedback reduces rate-specific responses in the right cortical hemisphere during the entrainment echo

A decrease in phase similarity does not necessarily mean that phases become less consistent across trials (a property measured as the RSR): Phases can remain consistent across trials but diverge from the template phase. We therefore tested whether entrainment echoes (RSR during silent periods) and associated rate-specific connectivity (RSC during silent periods) were modulated by neurofeedback. We did not test for neurofeedback effects on entrainment as our results indicated that participants were unable to regulate phase similarity during the rhythmic speech sequences (**Fig. S3A**, **Fig. 3A-C**). For both RSR and RSC, we expressed values relative to the pre-training baseline (by subtracting the baseline value within each participant). We then tested for (1) general neurofeedback effects by contrasting the average RSR/RSC across neurofeedback blocks between congruent and incongruent conditions; (2) carry-over effects by contrasting post-training baselines between conditions; and (3) neurofeedback effects that develop over time by contrasting the slopes of regression lines between conditions.

**Figs. 4 and 5** illustrate how the RSR changed during and after neurofeedback, at both the MEG sensor level and in selected source-level ROIs. During neurofeedback blocks (**Fig. 4A,C**), we found a relative decrease in RSR in the congruent condition that was most evident in the right IFG (**Fig. 4C**) but did not survive correction for multiple comparisons (*pars triangularis*: t(20) = −2.21, p = .04, FDR-corrected p = .20). In the following post-training baseline, this RSR decrease in the right IFG (**Fig. 4D**) was even stronger and reached significance (*pars opercularis*: t(20) = −3.01, p = .007, FDR-corrected p = .03; *pars triangularis*: t(20) = −3.51, p = .002, FDR-corrected p = .02). On the sensor level, this effect was reflected in a general decrease in RSR values in the right hemisphere (**Fig. 4B**). Again, it was only observed at 7.5 Hz (**Fig. S1K**) but not at 3 Hz (**Fig. S1J**).

**Figure 4.**
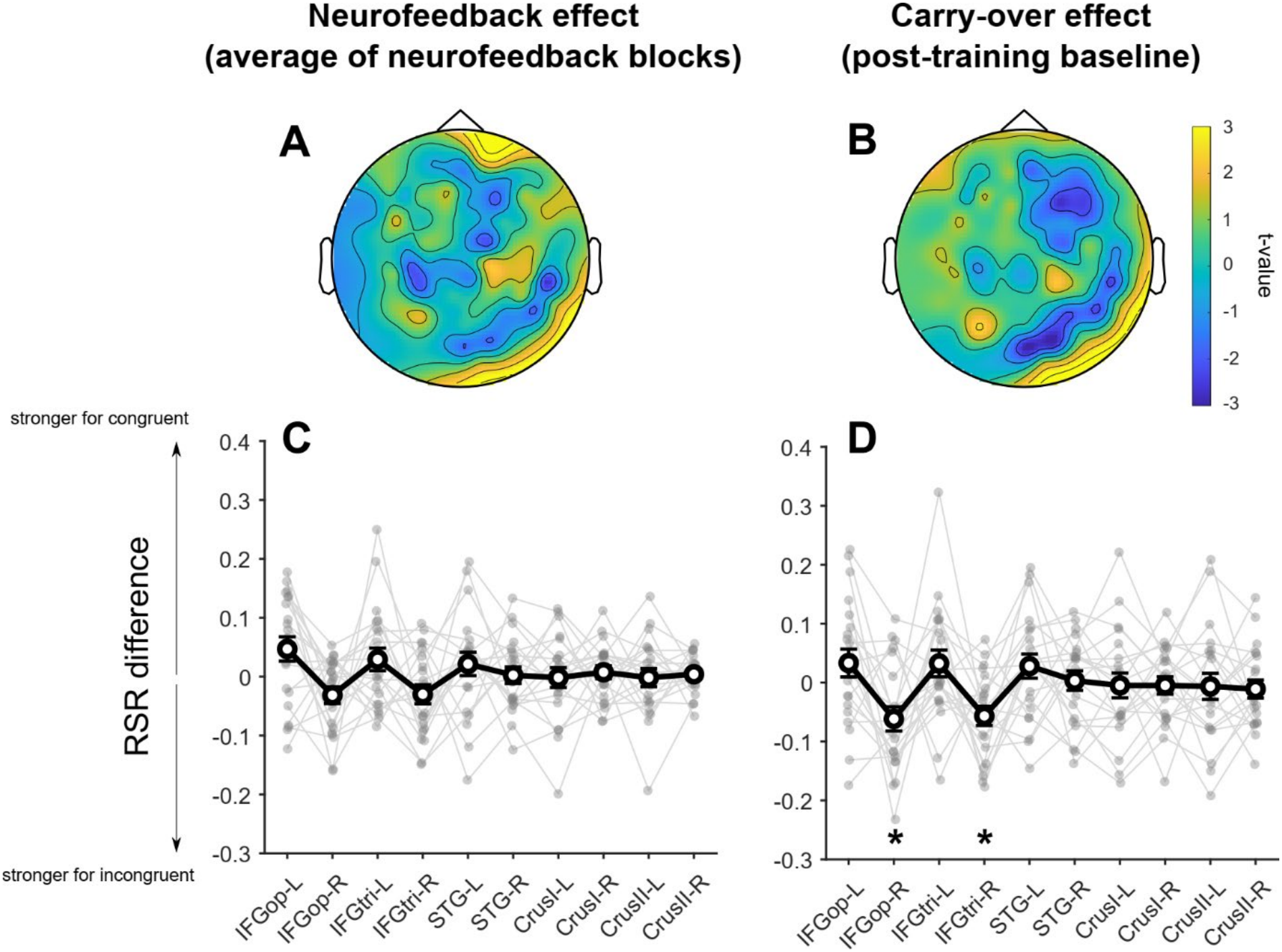
RSR contrasts between feedback conditions on the sensor level (A,B) and for selected source ROIs (C,D). Results shown are based on RSR values expressed relative to the pre-training baseline (within-subject subtraction). Contrasts (as t-values in A,B and condition differences in C,D) are shown for the average across feedback blocks to quantify generic effects of neurofeedback (independent of time) in A,C, and for the post-training baseline to quantify carry-over effects in B,D. All other conventions for panels C,D as in Fig. 2C.

**Figure 5.**
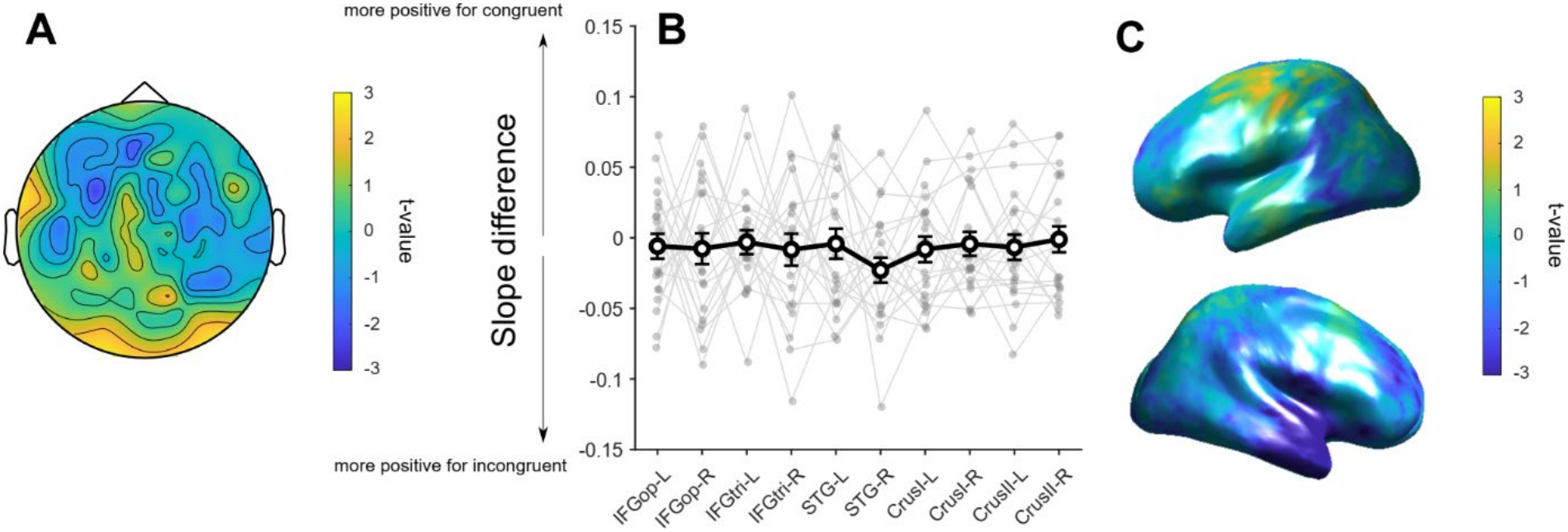
Change in RSR during neurofeedback. **A.** Condition contrast (congruent vs incongruent) of the slope of a linear regression line fitted to RSR across the three feedback blocks. **B.** Difference in slope between feedback conditions for selected source-level ROIs. All other conventions as in Fig. 2C. **C.** Same as A, but computed from source-localised RSR values.

**Fig. 5** illustrates linear changes in RSR during the course of neurofeedback. On the MEG sensor level (**Fig. 5A**), we observed a pattern of decreasing RSR over time that was stronger in the congruent than in the incongruent condition across the majority of sensors, without reaching statistical significance (no cluster detected). Source-level analyses showed a similar pattern of decreasing RSR in the right hemisphere (**Fig. 5C**) with a focus on the right STG (**Fig. 5B**), but again, this effect did not reach statistical significance (all corrected p > 0.05).

Together, the decrease in phase similarity in right posterior MEG sensors during congruent neurofeedback (**Fig. 3D,E**) was accompanied by a pattern of general right-hemispheric decrease in rate-specific responses during the entrainment echo, particularly in the IFG, and strongest in the post-training baseline.

### Neurofeedback changes cortico-cerebellar connectivity during the entrainment echo in favour of a cortical dominance

Finally, we examined differences in rate-specific connectivity between neurofeedback conditions during the entrainment echo. We did not find a clear effect of condition (all corrected p > 0.05), neither for the average RSC during neurofeedback blocks (**Fig. S4A**), nor for post-training RSC (**Fig. S4B**). However, we found that the connectivity between left Crus I/II and the left STG became significantly more negative during congruent than during incongruent neurofeedback (**Fig. 6A**; t(20) = −3.49, p = .002, FDR-corrected p = .03). Like most effects reported here, it was present at 7.5 Hz (**Fig. S1M**) but not at 3 Hz (**Fig. S1L**). **Fig. 6B** shows that this connectivity change was driven by opposite changes in RSC during congruent vs incongruent neurofeedback that disappeared in the post-training baseline. A negative RSC indicates rate-specific connectivity from left STG to left Crus I/II, while previous work demonstrated connectivity from Crus I/II to left auditory regions in the absence of neurofeedback^1^. As our neurofeedback aimed at increasing entrainment echoes in left auditory cortical areas, possibly to the detriment of cerebellar entrainment echoes, this finding suggests that this approach indeed biased the driving force in cortico-cerebellar connectivity in favour of the neocortex.

**Figure 6.**
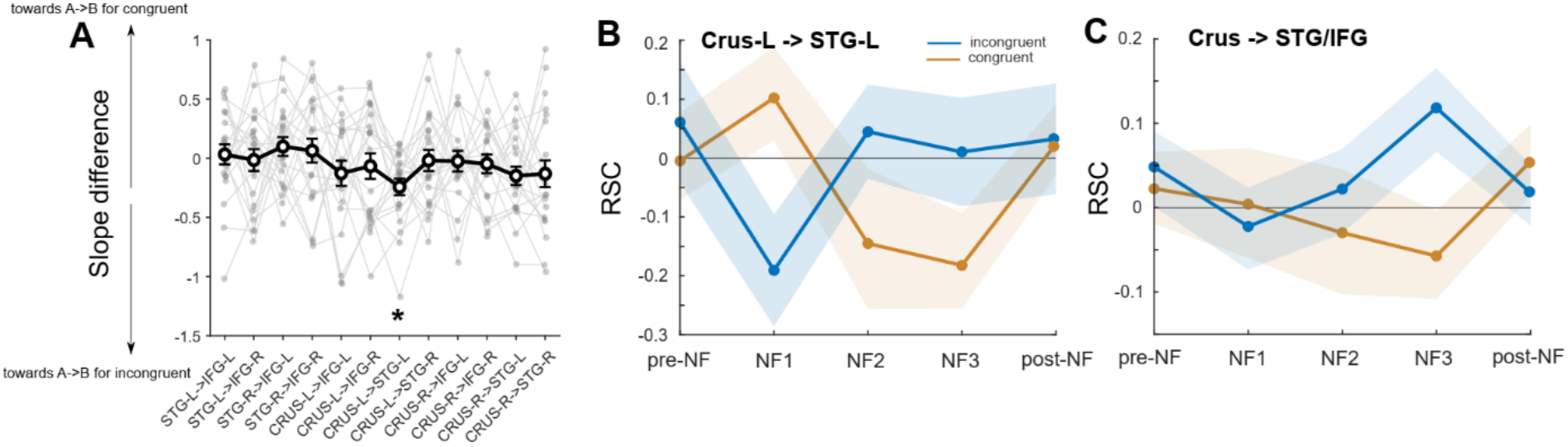
Change in rate-specific connectivity (RSC) during and after neurofeedback. **A.** Condition difference (congruent vs incongruent) in the slope of a linear regression line fitted to RSC across the three feedback blocks, for pairs of source-level ROIs. The sign of RSC indicates the direction of connectivity (ROI A driving ROI B or vice versa). The slope difference therefore indicates a change in RSC towards a specific direction between the two ROIs. Data from Crus I and II was combined. All other conventions as in Fig. 2C. **B,C.** RSC as a function of experimental block, for the connectivity between left Crus I/II and the left STG (B), and between bilateral Crus I/II and bilateral STG and IFG (C). The shaded areas depict the SEM.

In our final analysis, we addressed the pattern of decreasing RSR during congruent neurofeedback in most of the neocortex, at least numerically (**Fig. 5C**). We tested if this RSR decrease is related to changes in cortico-cerebellar connectivity by averaging regression slopes (i.e. linear changes in RSC) across cortico-cerebellar ROI combinations and contrasting them between neurofeedback conditions. As illustrated in **Fig. 6C**, we found that cortico-cerebellar connectivity became significantly more negative during congruent neurofeedback (t(20) = −2.34, p = .03). Negative RSC values correspond to a cortical driver in cortico-cerebellar connectivity. This result further supports the notion that the neurofeedback approach biased cortico-cerebellar connectivity in favour of a cortical dominance.

## Discussion

### Cerebellar entrainment echoes are replicable

In this study, we used rhythmic speech sequences to induce brain responses at the stimulus rate that can be measured after stimulus offset, a phenomenon termed entrainment echoes^1–3^. While previous work has used English sentences presented at 2 Hz and 3 Hz^1,2^, we demonstrate here that entrainment echoes can also be induced by German sentences presented at 3 Hz and 7.5 Hz (**Fig. 2**). Unexpectedly, most effects reported here, including the entrainment echo itself and neurofeedback effects on phase similarity, were only present at 7.5 Hz but not at 3 Hz (**Fig. S1**). In earlier work, cerebellar entrainment echoes were visible at 2 Hz but reduced at 3 Hz^1^. These results suggest that 3-Hz stimulation is not ideal to produce entrainment echoes and that slower or faster rates are required – consistent with the notion that audition has multiple “preferred” rates (for review, see refs^15,16^). It is of note that sequences of isolated monosyllabic words are likely to be close to unintelligible when time-compressed to a rate of 7.5 Hz. In our previous work, unintelligible (1-channel noise-vocoded) speech did not produce reliable entrainment echoes^2^. Conversely, rhythmic sequences of pure tones did produce such echoes in the probability of reporting an auditory target after sequence offset, with the strongest effect after sequences presented between 6 Hz and 8 Hz^3^. Our current results therefore suggest that speech intelligibility is not necessary for producing entrainment echoes. It remains an open question whether *identifying* a stimulus as speech (which is, while not assessed systematically, likely the case for time-compressed 7.5-Hz speech, but not for 1-channel noise-vocoded speech) enhances entrainment echoes. A previous study supports this notion, reporting that training to identity a rhythmic stimulus as speech improves the perception of its rhythm^17^.

A previous study^1^ has shown that entrainment echoes originate from the cerebellum, a finding that we replicated here. Not only was the topographical distribution of the echo (**Fig. 2B**) strikingly similar to that observed in previous work (cf. inset in **Fig. 2B**) – including its left-lateralisation –, but we also replicated its localisation to the cerebellar subregions Crus I/II. Rate-specific responses in Crus I/II were relatively weak during entrainment (**Fig. 2C**), but became dominant after stimulus offset (**Fig. 2D**). This dissociation between entrainment and entrainment echo, together with the latter’s relatively late timing (**Fig. 2E,F**) suggests that the two are distinct phenomena, a notion already mentioned previously^1^. The functional significance of the entrainment echo remains under-investigated, but the fact that it represents a (preceding or upcoming) stimulus rate suggests that it may serve to anticipate future events, or to update a temporal prediction based on the preceding stimulus rhythm (see ref^1^ for a more detailed discussion). Such a function would be consistent with the established role of the cerebellum and its cortical connectivity in temporal predictions^18–21^ and speech processing^8,22^. Here, Crus I/II stand out, as they seem more involved in speech perception than production^8^, and in higher-level cognitive functions in general^6^. Several cognitive or neurological disorders have been associated with alterations in temporal prediction, and many of them – including autism^23^, schizophrenia^24^ and Alzheimer’s disease^25^ – show abnormalities in Crus I/II. More work is required to test whether responses in Crus I/II are preferentially elicited by certain acoustic modulation rates. However, studies in rats found that neurons in Crus II exhibit spontaneous activity at 7-8 Hz^26^, and respond most strongly to somatosensory stimulation if it occurs at 6-8 Hz^27^. This preferred rate is close to the 7.5 Hz speech that produced the strongest effects here (**Fig. S1**) and the 6-8 Hz tone sequences that evoked the strongest perceptual entrainment echoes^3^, raising the possibility that a preference for this frequency range generalises across modalities. Together, these findings establish cerebellar entrainment echoes as a robust and replicable phenomenon, and reveals them as a potential neural marker of higher-level temporal-cognitive functions and their pathological alterations.

### Neurofeedback does not induce auditory cortical entrainment echoes, but decreases rate-specific responses in right fronto-temporal regions

Despite the importance of auditory cortical regions in speech processing, they exhibit relatively weak entrainment echoes. Here, we aimed to test whether auditory cortical echoes can be induced by neurofeedback, and whether inducing such cortical echoes would affect the typically dominant cerebellar echoes. As the quantification of entrainment (and its echoes) requires an integration of responses over time and therefore precludes instantaneous feedback (see Online Data Processing), we asked participants to regulate the phase similarity between their current response in a selected “auditory” MEG sensor and a pre-training phase template. A successful regulation would make the phase of the response increasingly similar to the template and, consequently, increasingly consistent across trials. This phase consistency formed the basis of our definition of entrainment (during speech sequences) and entrainment echoes (during the subsequent silent period), respectively.

However, phase similarity at the feedback sensor did not increase during neurofeedback training (**Fig. 3C,F, left**), nor did neurofeedback alter entrainment or entrainment echoes (measured as RSR) in this particular sensor or left temporal brain regions (**Fig. 4**, **Fig. 5**). At first glance, this finding seems to indicate that auditory cortical entrainment echoes are simply too weak to be modulated. However, neurofeedback did affect both phase similarity and entrainment echoes (but not entrainment) in other sensors and brain regions. Specifically, phase similarity during the entrainment echo decreased significantly over time in a right fronto-central sensor cluster (**Fig. 3B**) that typically responds strongly to speech sounds (cf. **Fig. 2A**). This effect was accompanied by a decrease in RSR in the right STG and IFG (**Fig. 4B**, **Fig. 5B,C**) that became stronger over time (**Fig. 5B,C**) and persisted in the right IFG after training (**Fig. 4D**). This effect is unlikely to reflect a general effect of neurofeedback training (as opposed to a specific effect of regulating phase similarity at the stimulus rate), as the decrease in phase similarity was not observed, and was even reversed, in the incongruent condition (**Fig. 3D**). Nevertheless, the effect was not expected initially, and we can only speculate about the underlying neural mechanisms. A similar right-hemispheric pattern, centred on STG and IFG, was observed in our earlier work, which identified RSC from right fronto-temporal regions to Crus I/II during unintelligible speech (cf. Fig. 2B in ref^1^). In contrast, left fronto-temporal regions, where the feedback sensor was located in the present study, were driven by Crus I/II. We speculate that the cerebellar dominance in entrainment echoes and its influence on left fronto-temporal regions may have prevented participants from efficiently regulating the latter in the present study, and that the RSR decrease in the right STG/IFG reflects an attempt to reduce this cerebellar dominance through the connectivity between right fronto-temporal regions and Crus I/II. This hypothesis can explain why cortico-cerebellar connectivity during the entrainment echo changed gradually from a cerebellar to a cortical dominance in our data, but only during congruent neurofeedback (**Fig. 6**). Nevertheless, it remains unclear why phase similarity in the feedback sensor and RSR in Crus I/II were both unaffected by neurofeedback Our results therefore provide preliminary evidence that entrainment echoes are sensitive to changes in cortico-cerebellar interactions and may be regulated to some degree by neurofeedback. While the intended target was not successfully regulated, the training nevertheless produced changes elsewhere in the network. The processes underlying the observed effects are more complex than initially anticipated, and further work is required to understand them.

### Limitations and Outlook

Not much is known about the use of neurofeedback to modulate entrainment echoes and, given the link between Crus I/II and multiple pathologies^23–25^, our study therefore needs to be seen as a first step towards the development of methods to modulate these responses. It remains unclear whether phase similarity is an efficient measure for training entrainment echoes. Indeed, a change in phase similarity does not necessarily have to go along with an equivalent change in RSR, as phases can remain consistent across trials even if their similarity to a template phase changes. Nevertheless, our results for phase similarity and RSR converged in the present study, as both showed a decrease in the right STG/IFG (**Fig. 3-5**).

Moreover, future studies could provide feedback from a sensor associated with cerebellar echoes (**Fig. 2B**) and examine the effects on activity in cortical regions of interest. Training to both increase and decrease phase similarity in the cerebellum would be informative and could provide further insights into the neural mechanisms underlying entrainment echoes and neurofeedback. Finally, an alternative to neurofeedback is transcranial alternating current stimulation (tACS), which can alter brain activity in a frequency-specific manner. Indeed, tACS has been used to modulate both speech processing by manipulating entrainment^2,28–33^, and cerebellar activity^34,35^. The use of tACS to modulate (cerebellar or cortical) entrainment echoes is therefore a plausible direction for future research.

Another limitation of the present work is that we did not test for behavioural consequences of the neurofeedback training or its neural effects. Neurofeedback training may require substantial cognitive resources, as participants need to learn to control their own brain responses, and an additional behavioural task might have prevented them from learning efficiently. Given a likely role of entrainment echoes in temporal prediction^1^, it is possible that phase similarity neurofeedback also alters temporal predictions. However, this remains a hypothesis that needs to be tested in future work.

## Conclusion

Our findings replicate cerebellar entrainment echoes and extend their occurrence to German speech presented at 3 Hz and 7.5 Hz. Our results pattern further supports the notion that cerebellar entrainment echoes reflect a phenomenon that is distinct from entrainment and potentially related to temporal prediction. Neurofeedback did not increase echoes in the targeted auditory cortical regions, but decreased phase similarity and rate-specific responses in right fronto-temporal regions and rate-specific connectivity between Crus I/II and the left STG, suggesting that entrainment echoes and associated processes can be modulated indirectly through changes in network dynamics. These findings provide a basis for further investigating and modulating the mechanisms and functional significance of entrainment echoes and their potential relevance to disorders involving temporal prediction.

## Methods

### Participants

Twenty-three healthy participants gave written informed consent prior to participation. The data from two participants was incomplete due to technical problems during the recording and therefore excluded from the analysis. Consequently, results described here are based on data from twenty-one participants (11 female; 32 ± 4 years old, mean ± std). The study was approved by the Ethics committee at the University of Leipzig (protocol number 221/23-ek).

### Apparatus and Stimuli

Participants were asked to listen to 4-s sequences of monosyllabic German words, presented rhythmically (**Fig. 1A**). The original recording consisted of a pool of 849 words, spoken by a male speaker to a 2-Hz metronome beat. These words were time-compressed to a rate of 3-Hz and 7.5-Hz, respectively, using the Pitch-Synchronous Overlap-and-Add (PSOLA) algorithm. The metronome beat was then removed from the sound files for stimulus presentation. Individual words were combined randomly to form the 4-s sequences (i.e. there were 12 words in a 3-Hz sequence, and 30 words in a 7.5-Hz sequence). The recording to the metronome beat ensured that “perceptual centers^36^” of individual words were equidistant in time and the speech sequences therefore appeared rhythmically in a perceptual sense.

Matlab 2019a (The MathWorks Inc, Natick, MA, USA) with the Psychtoolbox^37^ was used to present visual feedback and stream sound sequences to a Fireface UCX (RME Audio, Heimhausen, Germany) soundcard. Audio signals were presented via an MEG-compatible pneumatic headphone system (Earplugs: ER3-14A/B by Etymotic Research Inc., Elk Grove Village IL, USA. Loudspeaker: Model TIP-300 by Nicolet, Biomedical Madison, WI, USA. Plastic tubes of 50 cm length connected these speakers with the earplugs). Real-time analysis of MEG signals (see below) was performed using the fieldtrip^38^ toolbox for Matlab and the circular statistics toolbox^39^.

### Experimental design

The experimental design is illustrated in **Fig. 1D**. Participants received congruent and incongruent neurofeedback training during two separate experimental sessions on different days (at least 3 days apart; average: 7 ± 5 days, random order). Each session consisted of two runs that differed in the rate of the presented speech sequences (3 Hz or 7.5 Hz; random order) but were otherwise identical. Each run consisted of a pre-training baseline, three neurofeedback training blocks, and one post-training baseline. Each block (baseline or training) contained 68 speech sequences that were separated from each other by a silent period of 2-4 s (**Fig. 1A**) during which entrainment echoes were quantified in offline analyses as done previously^1,2^ (see below). During all neurofeedback training blocks, participants received feedback on the phase similarity between their instantaneous response and a phase template established in the pre-training baseline (see below). During congruent neurofeedback, this feedback was given for a frequency that matched the stimulus rate (3 Hz or 7.5 Hz). During incongruent neurofeedback, frequency for feedback and stimulus rate mismatched. Feedback was given continuously, during both the speech sequence (i.e. during putative entrainment) and the subsequent silent period (i.e. during the putative entrainment echo).

During feedback blocks, participants were instructed that the visual feedback on the screen (**Fig. 1C**) illustrates how strongly their brain activity follows the rhythm of the rhythmic speech sequence. They were asked to try to keep the feedback circle at the highest vertical position possible. They were also instructed to particularly focus on the silent periods between speech sequences. They were encouraged to try different strategies, for example imagining the sequence to continue after the end, but to avoid rhythmic (including eye) movements. During the post-training baseline, participants were instructed to apply any strategy that they considered successful during the feedback blocks, despite the absence of feedback.

After each experimental session, participants were asked to indicate whether they belief that they were successful in controlling their brain activity, which strategies they employed to control their brain activity, and which of those strategies worked best. After the final session, they were informed about the goals of the study and the order of experimental conditions (congruent and incongruent).

### Magnetoencephalography (MEG)

MEG was recorded at a sampling rate of 1 kHz using a 306-channel whole-head system (MEGIN Vectorview, MEGin, Helsinki, Finnland) with online filters at 0.1 Hz and 330 Hz. The location of 3 anatomical landmarks (nasion, left and right tragus) were digitized along with the position of 5 head-position indicator (HPI) coils and >200 head shape points using a Polhemus Fasttrack (Polhemus, Colchester, VT, USA). HPI coils were used for continuous head position tracking throughout the recordings.

### Neurofeedback (Online Data Processing)

The aim of the study was to give participants near-instantaneous feedback about their own entrainment (neural responses phase-locked to the stimulus) and, particularly, entrainment echoes (responses at the stimulus rate measured after stimulus offset). Quantifying entrainment in real-time poses a significant challenge. Entrainment describes the phase locking between two signals across time, or the phase consistency of a signal across repetitions (e.g., trials). Related metrics, such as inter-trial coherence (ITC) or phase locking value (PLV), require responses to be integrated over a sufficient amount of time or repetitions. This is, however, impractical for neurofeedback applications as it precludes instantaneous feedback.

In order to provide such instantaneous feedback on participants’ responses related to entrainment and the subsequent echoes, we implemented the following approach. During the pre-training baseline, we established an individual phase template for each participant. This template was based on the notions that (1) entrainment and entrainment echoes are two distinct, possibly independent phenomena^1^ (see Introduction), and (2) the instantaneous phase during each of these phenomena (entrainment and entrainment echo) should progress at a constant rate.

We calculated ITC at a planar gradiometer pair (MEG1512+MEG1513; green sensor in **Figs. 1B, 2A**) across the 68 trials of the pre-training baseline and for the two frequencies that correspond to speech rates used (3 Hz and 7.5 Hz). The gradiometer pair served as the feedback sensor. ITC was computed from the output of a short-term Fast Fourier Transform (FFT, Hann window, 2000-ms sliding window, 50-ms steps) and the following equation:

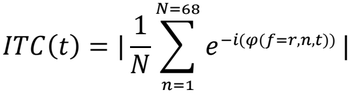

where *φ*(*f*, *n*, *t*) is the phase in trial *n* at frequency *f* and time point *t*, and *r* corresponds to the stimulus rate (3 Hz or 7.5 Hz). ITC was computed separately for each gradiometer in the pair and then averaged.

We identified the time point with the maximum ITC, separately for two time windows: One centred on the speech sequence (0 ms to 4000 ms relative to speech onset) and another one comprising the subsequent silent period (4500 ms to 6000 ms relative to speech onset). These two selected time points were taken as those where entrainment and entrainment echo were strongest, respectively, and the corresponding neural phase therefore most representative for these two phenomena in the individual participant. We then used the average phase (across trials) at these two time points to construct two oscillations (one for entrainment, the other for entrainment echo), extrapolating the phase over time under the assumption of a constant phase progression within each corresponding time window (during and after the speech sequence, respectively). The two oscillations were then connected to form a single template – **Fig. 1A** shows an example. As the two oscillations were not necessarily correlated in phase, a smooth phase transition was ensured by computing the phase difference between the two and applying step-wise phase shifts during a 500 ms time window from 4000 to 4500 ms relative to speech onset:

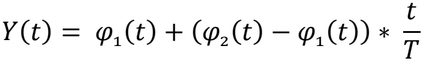

Where, *φ*_1_(*t*) and *φ*_2_(*t*) are the estimated phases of the entrainment and entrainment echo at time *t,* and *T* is the number of timepoints in the transition window, respectively.

During neurofeedback training, the individual template was streamed through an additional channel of the soundcard into a MISC channel of the MEG system, ensuring synchronization with the presented sounds. Throughout the trial, we computed the absolute circular difference between the instantaneous phase of the MEG signal at the feedback sensor and the template signal. To ensure fast online data processing, no filtering or any other pre-processing was performed before submitting data chunks to an FFT (Hann window, 2000-ms sliding window) for phase computation. No fixed step size was used as data was processed online as soon as it became available (approx. every 50 ms – 100 ms).

This phase difference was converted to a feedback measure, labeled as *phase similarity*. This measure ranges between 0 and 1, where 1 corresponds to the highest phase similarity between MEG signal and template:

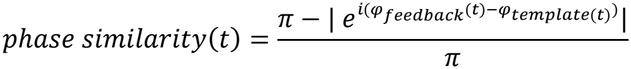

where *φ_feedback_* is the phase at 3 Hz or 7.5 Hz (depending on the condition), estimated from the feedback sensor at time t in the trial, and *φ_template_* is the template phase at the same time and frequency.

Phase similarity was visualized continuously as a circle moving vertically at the centre of a screen (**Fig. 1C**), where the bottommost and topmost positions corresponded to values of 0 (no similarity) and 1 (highest similarity), respectively. The color of the circle was adapted to its vertical position, with a phase similarity of 0 represented as red and a phase similarity of 1 represented as blue on an inverted 100 step jet colormap, respectively.

### Offline Data Analysis

#### Structural MRI

Anatomical T1-weighted images for each participant were obtained from an internal participants database at the Max-Planck Institute for Human Cognitive and Brain Science.

#### MEG Data Processing

External interference signals in the MEG were suppressed and head movements corrected using continuous HPI signals using spatiotemporal signal space separation (tSSS)^40,41^ using the implementation in MNE-Python^42^. tSSS was computed with an inside harmonic expansion order of L_in_= 8 and an outside harmonic expansion order of L_out_ = 3, and the correlation limit was set to 0.98. MEG data was subsequently analysed using the fieldtrip toolbox^38^ running in Matlab 2021a. Only data from gradiometers was used for analyses described below, except for source localisation, which was based on data from both sensory types. Data was filtered between 1 Hz and 40 Hz using a 4^th^-order, zero-phase Butterworth filter. Artefacts related to eye movements or blinks, cardiac activity or muscle activity were projected out of the data using independent component analysis (ICA) using the ‘runica’ algorithm implemented in fieldtrip. Data was downsampled to 125 Hz for the ICA, but the identified contaminated components were removed from the data at the original sampling rate (1 kHz).

MEG signals were segmented into epochs from −4 s to +3 s, relative to the first omitted word of each sequence. We then applied a short-term FFT (1000-ms sliding window, 20-ms steps, Hann window) to data from single trials. All neural analyses described below are based on this Fourier-transformed data.

We first computed time-resolved ITC, using the equation provided above, but separately for each of the 204 orthogonal planar gradiometers and a range of neural frequencies (1-10 Hz). ITC was then averaged across the two gradiometers in each pair, yielding one ITC value for each of the 102 sensors positions. ITC ranges between 0 and 1 and is high if phase, for a given time-frequency combination, is consistent across trials. Previous work has identified a “1/f component” in spectrally resolved ITC, i.e. an exponential decay when ITC is considered as a function of neural frequency^2^. As in this earlier work, 1/f-corrected ITC values were obtained by fitting a 1/f curve to the ITC as a function of frequency, separately for each participant, sensor, stimulus rate, and experimental condition, and by subtracting these fits from the corresponding data.

We then used 1/f corrected ITC values to calculate rate-specific responses (RSR^1,2^):

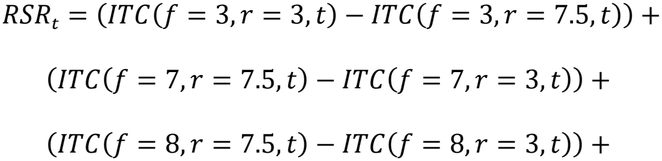

where *f* is the neural frequency for which ITC was determined and *r* is the sequence rate, respectively. A spectral resolution of 1 Hz (due to the window length of 1 s) prevented us from calculating ITC at 7.5 Hz. However, with such a resolution, a 7.5 Hz ITC would split into 7-Hz and 8-Hz frequency bins, which were therefore both included in the RSR calculation. The contrast between stimulation rates (*f = r* vs *f ≠ r*) ensures that an RSR is only larger than 0 if the frequency of a rhythmic response at time *t* is specific to the stimulation rate. For some analyses (**Fig. 2A-D**, **Fig. 3**), the RSR was averaged within time windows of interest: One to quantify entrainment (−1.5 to −0.5 s, relative to the first omitted word in the sequence) and the other to quantify entrainment echoes (+1s to +2.5 s). These time windows were chosen so that the two phenomena of interest (entrainment and entrainment echo) have reached a “stable state”, that is, are not measured too close to sequence onset and offset, respectively.

Source localisation of RSR was performed as described previously^1^. For this purpose, data from gradiometers and magnetometers were combined. MEG data were co-registered with individual T1-weighted structural MRI scans, individual lead fields were constructed, and individual anatomical data were spatially normalised to a standard MNI template. Separately for each of the two days of recording, we estimated a spatial filter for each participant using a linear constrained minimum variance (LCMV) beamformer^43^. According to previous work^1^, we only used data acquired during acoustic stimulation to estimate the filters (−3 s to −0.5 s relative to the first omitted word). This time window is not straightforward to compare with that used to quantify entrainment (described above), as the entrainment analysis includes a spectral analysis step (i.e. the FFT) that “smears” responses in time. Nevertheless, we ensured that results reported here did not change significantly when shorter or longer time windows were used to estimate spatial filters. We then applied the individually constructed spatial filters to the Fourier-transformed single-trial data, separately for each point in time. The spatially filtered,

Fourier-transformed single-trials were used to compute ITC and RSR, as described above, for each of 37163 voxels inside the brain. For analyses involving regions of interest (ROI) (**Fig. 2CD, 4CD, 5B, 6A**), values from voxels falling into the respective ROI were averaged, based on the AAL-Atlas^44^ in FieldTrip.

We used the Multivariate Granger Causality (MVGC) Toolbox^45^ to compute connectivity between source-level ROIs. For this purpose, MEG data was downsampled to 100 Hz and epochs were high-pass filtered again (cut-off frequency 1 Hz, 2nd-order, zero-phase Butterworth filter) to reduce residual low-frequency activity that may be amplified during source reconstruction and potentially affect MVGC estimates. The spatial filters described above and atlas-based parcellation were used to construct time series for each dipole orientation in source space, resulting in three time series per voxel in each ROI. We selected two time windows of interest for connectivity: one during entrainment (−1 s to 0 s, relative to the first omitted word) and another for the entrainment echo (+1 s to +2 s). While different analytical steps underlie the computation of ITC/RSR and connectivity and the time windows of interest are therefore not entirely comparable, these time windows were selected to be 1 s long to achieve equivalent spectral resolution. Moreover, we ensured that results did not change significantly when other time windows were used for connectivity analyses. Using singular value decomposition (SVD), the three strongest components (explaining most of the variance) from all dipoles in each ROI were extracted, and a multivariate autoregressive model was fitted to the corresponding time series in each of the two selected time windows. We used a model order of 6, identified as an optimal stable order according to the Bayesian Information Criterion. The model was transformed into the frequency domain to estimate spectral Granger causality. For each ROI pair, directional interactions were calculated between all component pairs, and summed to obtain an overall measure of information flow from ROI 1 to ROI 2 and from ROI 2 to ROI 1 at each frequency. The outcomes from this analytical step was used to compute the directed influence asymmetry index (DAI^46^) between two ROIs at frequency *f* and in each of the two time windows:

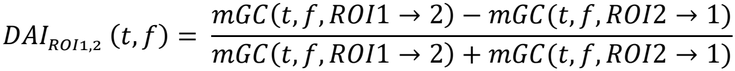

where the arrows refer to the direction of connectivity between the two ROI. The sign of DAI reflects the dominant direction of information flow between the two ROIs. As in previous work^1^, rate-specific connectivity (RSC) was computed in an analogous way to the RSR described above:

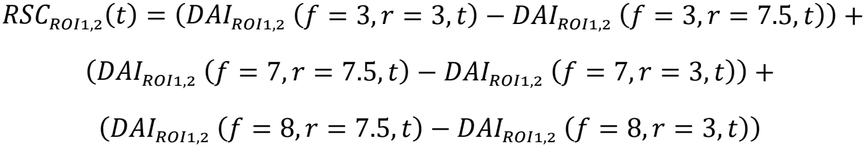

As for RSR, the RSC is reliably different from 0 only in the presence of connectivity between regions at a frequency that corresponds to the stimulation rate. As for DAI, its sign reflects the dominant direction of information flow.

Finally, phase similarity was computed for each of the 102 sensor positions (including the feedback sensor). To ensure comparable temporal and spectral resolutions, phase similarity was calculated from the same FFT output that was used to quantify RSR and RSC. The equation provided above was used for this purpose, but the phase from the feedback sensor (*φ_feedback_*) was replaced with the phase from other sensors. Note that the phase template was used to compute phase similarity was identical for all MEG sensors, obtained from the feedback sensor during the pre-training baseline.

## Statistical Analysis

RSR and RSC are 0 under the null hypothesis of no rate-specific responses or connectivity, and this property was exploited by our statistical analysis. We first tested for entrainment and entrainment echoes, respectively, and associated rate-specific connectivity, independent of neurofeedback. For this purpose, we averaged the RSR or RSC across feedback conditions and experimental blocks, as well as within the relevant time windows (see MEG Data Processing), and used t-tests to contrast the outcome with 0. This analysis was performed on the sensor level (**Fig. 2A,B**) and for selected source-level ROIs (**Fig. 2C,D**) for the RSR, and for combinations between source-level ROIs (**Fig. S2**) for the RSC. For the sensor level, we selected sensors that exhibited strong entrainment or entrainment echoes in a previous study^2^, respectively, and averaged RSR across these sensors before computing statistical values. These sensors are shown in the insets of **Fig. 2A,B**. For time-resolved RSR (**Fig. 2E,F**), source-level RSR and RSC, we applied FDR-correction to account for multiple comparisons. Due to clear directional hypotheses (RSR > 0), we applied one-tailed t-tests to test for entrainment and entrainment echoes, respectively. All other t-tests, including those for RSC and neurofeedback effects described below, were two-tailed.

We then tested whether participants were able to regulate the feedback measure provided and the impact of this training on entrainment, entrainment echo, and associated connectivity. For this purpose, we contrasted phase similarity, RSR, and RSC between congruent and incongruent conditions using paired t-tests. RSR and RSC measured in each experimental block were expressed relative to individual pre-training values (subtraction within subjects). To test for effects of neurofeedback that occur independent of time (i.e. that are stable across training blocks), we averaged phase similarity (**Fig. S3A,B**), RSR (**Fig. 4A,C**), and RSC (**Fig. S4A**) across the three training blocks before contrasting the outcomes between feedback conditions. To test for carry-over effects (that persist after training), we contrasted phase similarity (**Fig. S3C,D**), RSR (**Fig. 4B,D**) and RSC (**Fig. S4B**) in the post-training baseline (relative to the pre-training baseline) between feedback conditions. For analyses performed on data from all 102 sensors, we used cluster-based permutation tests (5000 permutations) to identify significant sensor clusters. The minimum number of neighbouring sensors to form a cluster was set to 1, as clusters that exhibit entrainment echoes are typically relatively small^2^. FDR-correction was used for other analyses where applicable.

Neurofeedback effects often develop over time throughout the training^12,14^. To account for this possibility, we fitted a linear regression line to the measures of interest (phase similarity in **Fig. 3**, RSR in **Fig. 5**, and RSC in **Fig. 6**) as a function of training block, and used the slope of this line (one for each participant and condition) as an indicator of neurofeedback effects that develop over time. We used t-tests to contrast the slope with 0 (to test for neurofeedback effects in each condition separately) or between feedback conditions, respectively. Cluster-based permutation tests and FDR-correction was applied as described above.

## Acknowledgements

We thank Yvonne Wolf-Rossier for assisting with data collection. This research was supported by a grant from the Agence Nationale de la Recherche (grant number ANR-21-CE37-0002, to BZ).

## Data Availability Statement

Data analysis code is available in the following repository: https://doi.org/10.5281/zenodo.24782033

Data will be made available upon publication in the same repository.

## CRediT author statement

**Florian H. Kasten:** Conceptualization, Methodology, Software, Investigation, Data Curation, Writing – Review and Editing, Visualization, **Burkhard Maess:** Methodology, Software, Investigation, Writing – Review and Editing, Project administration **Benedikt Zoefel:** Conceptualization, Methodology, Software, Formal Analysis, Supervision, Writing – Original Draft, Visualization, Funding Acquisition, Project administration

## References

1. Zoefel, B., Abbasi, O., Gross, J. & Kotz, S. A. Entrainment echoes in the cerebellum. Proceedings of the National Academy of Sciences 121, e2411167121 (2024).

2. van Bree, S., Sohoglu, E., Davis, M. H. & Zoefel, B. Sustained neural rhythms reveal endogenous oscillations supporting speech perception. PLOS Biology 19, e3001142 (2021).

3. L’Hermite, S. & Zoefel, B. Rhythmic Entrainment Echoes in Auditory Perception. J. Neurosci. 43, 6667– 6678 (2023).

4. Zoefel, B., ten Oever, S. & Sack, A. T. The Involvement of Endogenous Neural Oscillations in the Processing of Rhythmic Input: More Than a Regular Repetition of Evoked Neural Responses. Front. Neurosci. 12, (2018).

5. Lakatos, P. et al. The spectrotemporal filter mechanism of auditory selective attention. Neuron 77, 750– 761 (2013).

6. Buckner, R. L. The Cerebellum and Cognitive Function: 25 Years of Insight from Anatomy and Neuroimaging. Neuron 80, 807–815 (2013).

7. Casto, C. et al. The cerebellar components of the human language network. Neuron 114, 1504–1523.e11 (2026).

8. Skipper, J. I. & Lametti, D. R. Speech Perception under the Tent: A Domain-general Predictive Role for the Cerebellum. Journal of Cognitive Neuroscience 33, 1517–1534 (2021).

9. Cope, T. E. et al. Evidence for causal top-down frontal contributions to predictive processes in speech perception. Nat Commun 8, 2154 (2017).

10. Sohoglu, E., Peelle, J. E., Carlyon, R. P. & Davis, M. H. Predictive top-down integration of prior knowledge during speech perception. J Neurosci 32, 8443–8453 (2012).

11. Blank, H. & Davis, M. H. Prediction Errors but Not Sharpened Signals Simulate Multivoxel fMRI Patterns during Speech Perception. PLOS Biology 14, e1002577 (2016).

12. Zoefel, B., Huster, R. J. & Herrmann, C. S. Neurofeedback training of the upper alpha frequency band in EEG improves cognitive performance. NeuroImage 54, 1427–1431 (2011).

13. Marzbani, H., Marateb, H. R. & Mansourian, M. Neurofeedback: A Comprehensive Review on System Design, Methodology and Clinical Applications. Basic Clin Neurosci 7, 143–158 (2016).

14. Enriquez-Geppert, S., Huster, R. J. & Herrmann, C. S. EEG-Neurofeedback as a Tool to Modulate Cognition and Behavior: A Review Tutorial. Front. Hum. Neurosci. 11, (2017).

15. Zoefel, B. & Kösem, A. Neural tracking of continuous acoustics: properties, speech-specificity and open questions. European Journal of Neuroscience 59, 394–414 (2024).

16. Poeppel, D. & Assaneo, M. F. Speech rhythms and their neural foundations. Nat Rev Neurosci 21, 322– 334 (2020).

17. Zoefel, B., Gilbert, R. A. & Davis, M. H. Intelligibility improves perception of timing changes in speech. PLOS ONE 18, e0279024 (2023).

18. Breska, A. & Ivry, R. B. The human cerebellum is essential for modulating perceptual sensitivity based on temporal expectations. eLife 10, e66743 (2021).

19. Kotz, S. A., Stockert, A. & Schwartze, M. Cerebellum, temporal predictability and the updating of a mental model. Philos Trans R Soc Lond B Biol Sci 369, 20130403 (2014).

20. Breska, A. & Ivry, R. B. Context-specific control over the neural dynamics of temporal attention by the human cerebellum. Science Advances 6, eabb1141 (2020).

21. Stockert, A., Schwartze, M., Poeppel, D., Anwander, A. & Kotz, S. A. Temporo-cerebellar connectivity underlies timing constraints in audition. eLife 10, e67303 (2021).

22. Schwartze, M. & Kotz, S. A. Contributions of cerebellar event-based temporal processing and preparatory function to speech perception. Brain Lang 161, 28–32 (2016).

23. Hanzel, M. et al. Mice lacking Astn2 have ASD-like behaviors and altered cerebellar circuit properties. Proc Natl Acad Sci U S A 121, e2405901121 (2024).

24. Kühn, S., Romanowski, A., Schubert, F. & Gallinat, J. Reduction of cerebellar grey matter in Crus I and II in schizophrenia. Brain Struct Funct 217, 523–529 (2012).

25. Tang, F. et al. Differences Changes in Cerebellar Functional Connectivity Between Mild Cognitive Impairment and Alzheimer’s Disease: A Seed-Based Approach. Front Neurol 12, 645171 (2021).

26. Hartmann, M. J. & Bower, J. M. Oscillatory Activity in the Cerebellar Hemispheres of Unrestrained Rats. Journal of Neurophysiology 80, 1598–1604 (1998).

27. Hanson, C. L., Chen, G. & Ebner, T. J. Role of climbing fibers in determining the spatial patterns of activation in the cerebellar cortex to peripheral stimulation: an optical imaging study. Neuroscience 96, 317–331 (2000).

28. Wilsch, A., Neuling, T., Obleser, J. & Herrmann, C. S. Transcranial alternating current stimulation with speech envelopes modulates speech comprehension. Neuroimage 172, 766–774 (2018).

29. Keshavarzi, M., Varano, E. & Reichenbach, T. Cortical Tracking of a Background Speaker Modulates the Comprehension of a Foreground Speech Signal. J. Neurosci. 41, 5093–5101 (2021).

30. Riecke, L., Formisano, E., Sorger, B., Başkent, D. & Gaudrain, E. Neural Entrainment to Speech Modulates Speech Intelligibility. Curr Biol 28, 161–169.e5 (2018).

31. Zoefel, B., Archer-Boyd, A. & Davis, M. H. Phase Entrainment of Brain Oscillations Causally Modulates Neural Responses to Intelligible Speech. Curr Biol 28, 401–408.e5 (2018).

32. Kasten, F. H. et al. Effects of transcranial alternating current stimulation (tACS) on neural oscillations in speech perception are replicable and predictable. *Brain Stimulation: Basic*, Translational, and Clinical Research in Neuromodulation 18, 1617–1619 (2025).

33. Riecke, L. & Zoefel, B. Conveying temporal information to the auditory system via transcranial current stimulation: 18th International Symposium on Hearing. Acta Acustica united with Acustica 104, 883–886 (2018).

34. Wessel, M. J., Draaisma, L. R. & Hummel, F. C. Mini-review: Transcranial Alternating Current Stimulation and the Cerebellum. Cerebellum 22, 120–128 (2023).

35. Ciricugno, A. et al. Effects of EEG-guided transcranial alternating current stimulation (tACS) of the cerebellum on motor behavior and electrophysiological activity. Neuroimage 317, 121350 (2025).

36. Scott, S. K. The point of P-centres. Psychological Research Psychologische Forschung 61, 4–11 (1998).

37. Brainard, D. H. The Psychophysics Toolbox. Spatial Vision 10, 433–436 (1997).

38. Oostenveld, R., Fries, P., Maris, E. & Schoffelen, J.-M. FieldTrip: Open Source Software for Advanced Analysis of MEG, EEG, and Invasive Electrophysiological Data. Computational Intelligence and Neuroscience 2011, 1–9 (2011).

39. Berens, P. CircStat: A MATLAB Toolbox for Circular Statistics. Journal of Statistical Software 31, 1–21 (2009).

40. Taulu, S., Simola, J. & Kajola, M. Applications of the signal space separation method. IEEE Trans. Signal Process. 53, 3359–3372 (2005).

41. Taulu, S. & Simola, J. Spatiotemporal signal space separation method for rejecting nearby interference in MEG measurements. Phys. Med. Biol. 51, 1759–1768 (2006).

42. Gramfort, A. et al. MEG and EEG data analysis with MNE-Python. Frontiers in Neuroscience 7, (2013).

43. Van Veen, B. D., Van Drongelen, W., Yuchtman, M. & Suzuki, A. Localization of brain electrical activity via linearly constrained minimum variance spatial filtering. IEEE Transactions on Biomedical Engineering 44, 867–880 (1997).

44. Tzourio-Mazoyer, N. et al. Automated anatomical labeling of activations in SPM using a macroscopic anatomical parcellation of the MNI MRI single-subject brain. Neuroimage 15, 273–289 (2002).

45. Barnett, L. & Seth, A. K. The MVGC multivariate Granger causality toolbox: a new approach to Granger-causal inference. J Neurosci Methods 223, 50–68 (2014).

46. Abbasi, O., Steingräber, N., Chalas, N., Kluger, D. S. & Gross, J. Spatiotemporal dynamics characterise spectral connectivity profiles of continuous speaking and listening. PLOS Biology 21, e3002178 (2023).

