## Supplementary Materials for "Neurofeedback training for auditory entrainment echoes"

* Corresponding author: benedikt.zoefel@cnrs.fr

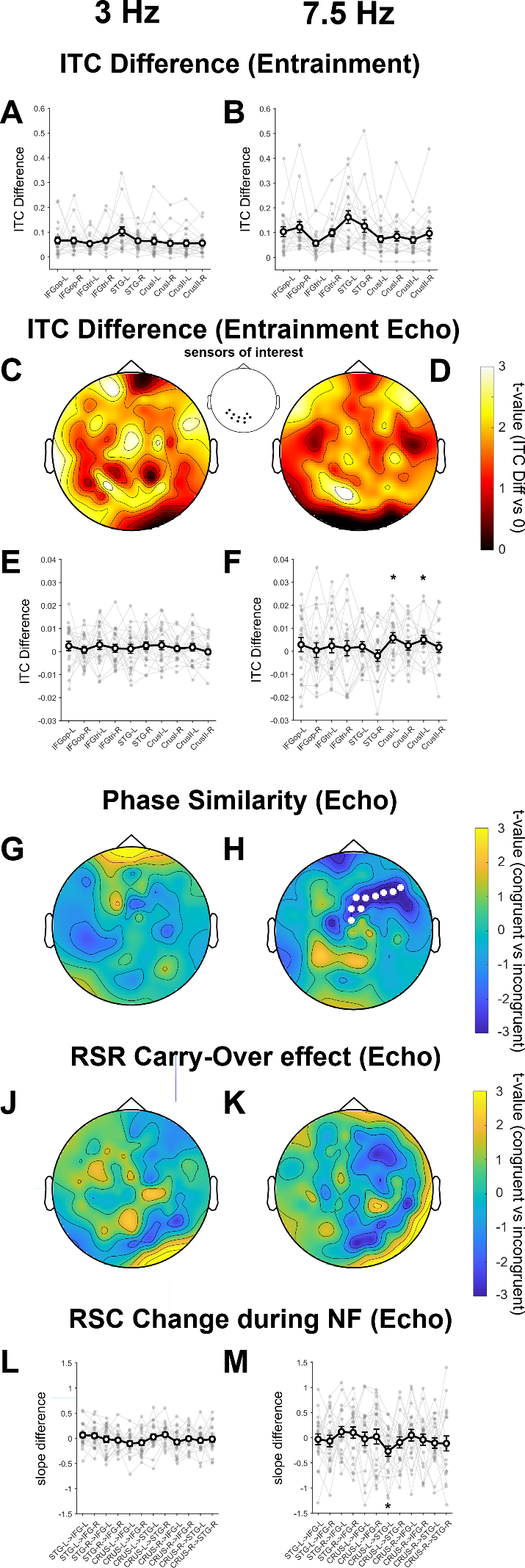
**Supplementary Figures**

***Figure S1. Separate results for the two neural frequencies of interest (3 Hz and 7.5 Hz).*** *For each panel, the respective measure (ITC, phase similarity of connectivity) at the neural frequency has been subtracted between matching and mismatching stimulus rate conditions (3 Hz or 7.5 Hz).* *Each panel has a corresponding main figure that shows results for the combined frequencies: A,B: Fig. 2C. C,D: Fig. 2B. E,F: Fig. 2D. G,H: Fig. 3E. J,K: Fig. 4B. L,M: Fig. 6A. All conventions as described in the legends for these main figures.*

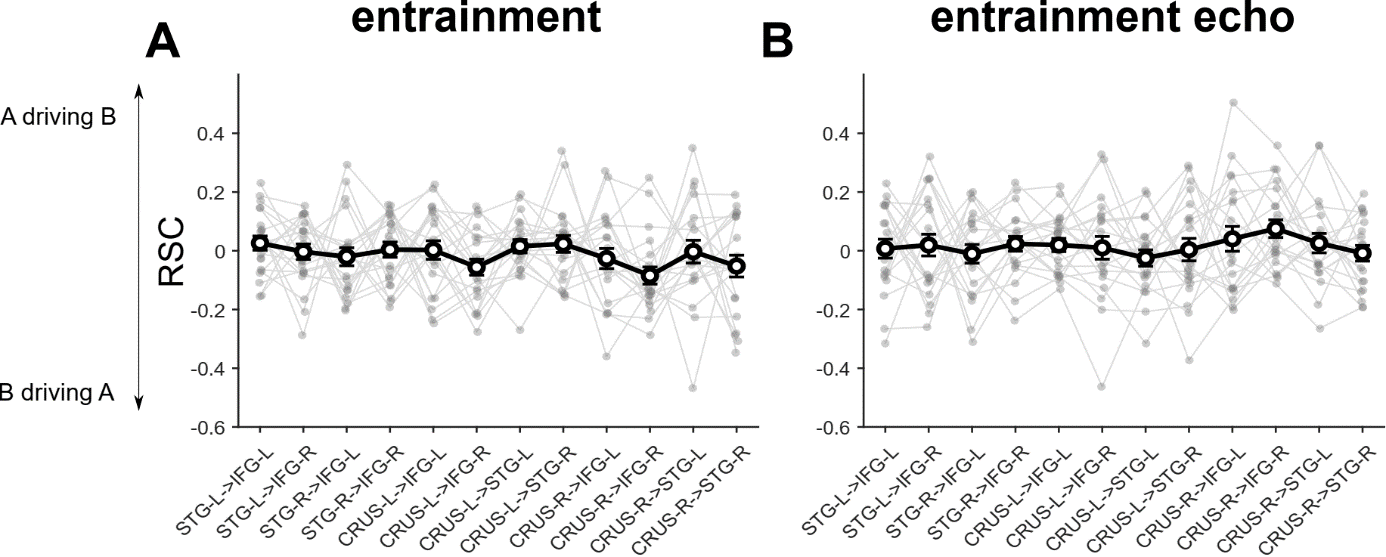

***Figure S2. Rate-specific connectivity (RSC) during speech sounds (i.e. during entrainment, panel A) and the subsequent silent period (i.e. during the entrainment echo, panel B).*** *RSC is shown for pairs of source-level ROIs where the sign of RSC indicates the direction of connectivity (ROI A driving ROI B or vice versa). The faint lines and filled circles show data from individual participants. The thicker lines and open circles with error bars correspond to the group average and its standard error of the mean (SEM), respectively.*

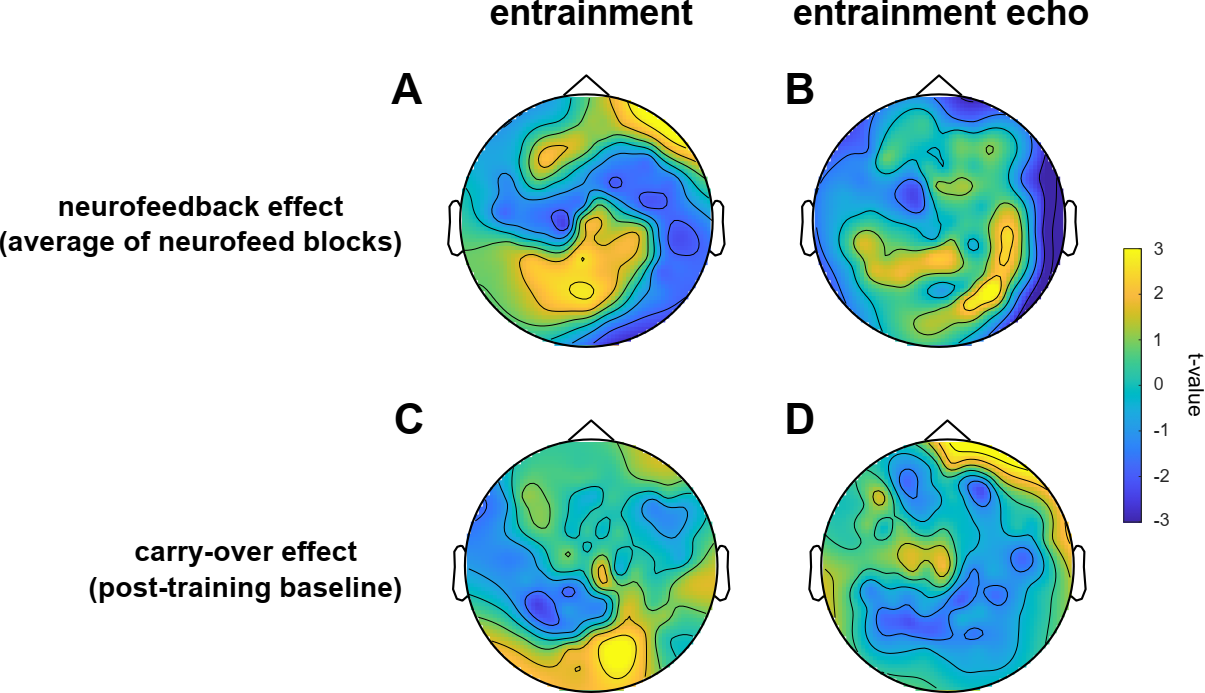

***Figure S3. Phase similarity results.*** *Phase similarity (relative to the pre-training phase template from the feedback sensor) during entrainment (A,C) and the entrainment echo (B,D) was computed at each of 102 MEG sensor positions and contrasted between congruent and incongruent conditions. For A,B, phase similarity was averaged across feedback blocks. C,D show the condition contrast for the post-training baseline.*

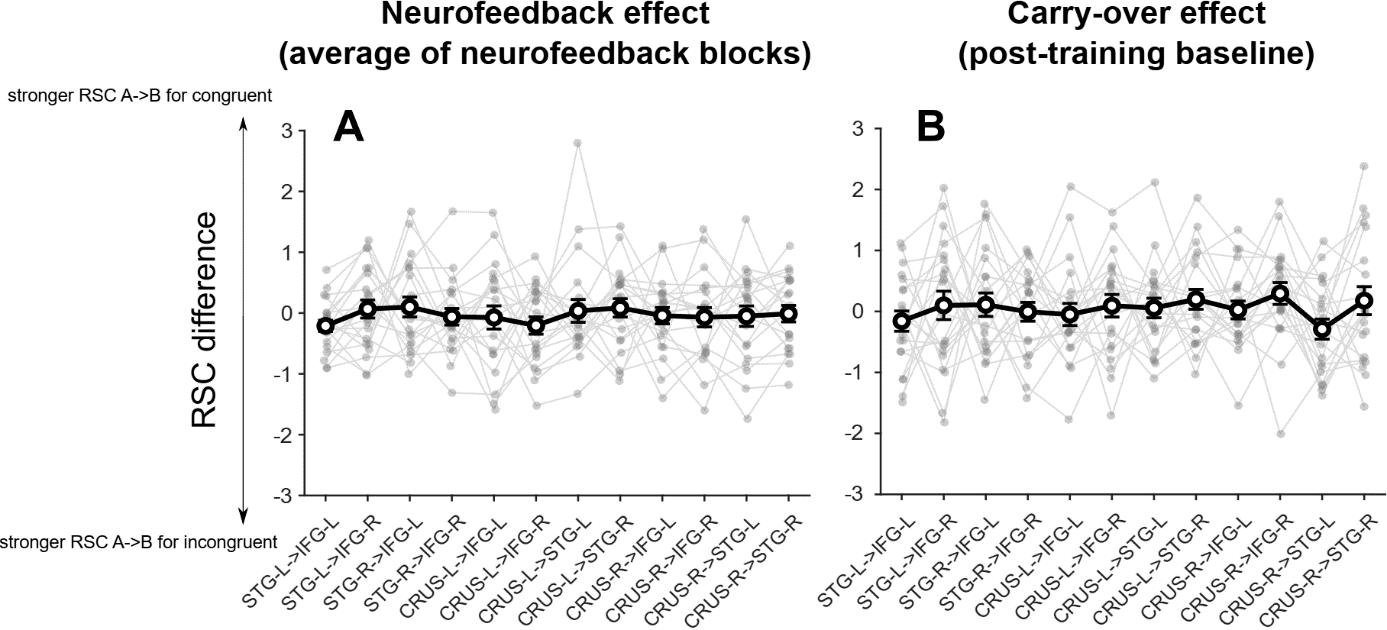

***Figure S4. RSC differences between feedback conditions.*** *Results shown are based on RSC values expressed relative to the pre-training baseline (within-subject subtraction). Panel A illustrates the average difference across the three feedback blocks and panel B illustrates the condition difference in the post-training baseline. All other conventions as in Fig. S1.*
